# The glial cation-chloride cotransporter *Ncc69* regulates heat- and bang-induced seizure susceptibility across distinct life stages in *Drosophila melanogaster*

**DOI:** 10.64898/2026.12.22.776101

**Authors:** Bernard Buczynski, Dionna L. DeFazio, Claire Sipes, Edward J. Murphy, Mar I. Hinestroza, Samantha Casciani, Marcus Williams, Sofia G. Pacheco, Xinyu Chen, Isiri P. Kadambi, Alexis S. Hill

**Affiliations:** Department of Neuroscience and Behavior, Barnard College, New York, New York, United States of America; Department of Biology, College of the Holy Cross, Worcester, Massachusetts, United States of America

## Abstract

The nervous system must employ homeostatic processes to effectively adapt to environmental challenges, such as fluctuations in temperature, allowing organisms to maintain critical behavioral and physiological stability. Here we demonstrate that in *Drosophila melanogaster*, the glial cation-chloride cotransporter *Ncc69* impacts susceptibility to heat-induced and bang-induced seizures due to function in neuropil ensheathing glia (EGN). Studies utilizing a temperature-sensitive Gal80 reveal that the impact of *Ncc69* on these two adult seizure susceptibility assays is due to its functions during distinct life stages, with a role in adulthood affecting bang-induced seizure susceptibility, and a developmental role, specifically during pupation, affecting heat-induced seizure susceptibility. While EGN have previously been shown to have phagocytic functions, our results indicate that manipulation of EGN *Ncc69* has no impact on axonal clearance following adult nerve injury. Rather, we find that EGN knockdown of *Ncc69* increases adult brain volume, a mechanism that may contribute to the impact of *Ncc69* on seizure susceptibility. Our findings highlight crucial developmental and adult functions of glia that significantly influence seizure susceptibility.

## Introduction

The activity of nervous systems must be precisely regulated in order for animals to respond appropriately to changing environmental conditions (1-3). The ability of the nervous system to adapt in a homeostatic manner and continue controlling critical bodily functions and behaviors is essential for survival. In humans, disruption of this homeostatic process can lead to seizures (4). Many studies have identified genes, molecular pathways, and circuit-level mechanisms by which neurons maintain this homeostasis (5-8). These studies have largely focused on physiological functions in neurons, while far less is understood regarding how glial cells and developmental processes support and modulate homeostatic responses to environmental stress. A better understanding of these mechanisms has broad implications for our basic knowledge of nervous system function, and for treatment of seizure disorders.

The fruit fly *Drosophila melanogaster* is an ideal animal model for studying glial and developmental contributions to homeostasis. As cold-blooded animals, flies require nervous systems with robust mechanisms for protection from environmental conditions. Extensive tools have been developed in flies for cell-type and developmental-stage specific genetic manipulation, and several behavioral assays can be used to assess seizure susceptibility in response to stressors, including heat, light and mechanical force (9). Many genes that regulate nervous system stability have been identified using these assays, several of which are homologous to human genes implicated in seizure disorders (10).

Ion channels and transporters play particularly important roles in regulating nervous system excitability. In humans, they serve as genetic causes of epilepsy and common targets for therapeutics (11). In neurons, ion channels and transporters are known to impact excitability through direct roles in establishing ion concentrations, resting membrane potential and action potential firing rates. More recent studies have indicated that they also impact neuronal excitability through mechanisms that are less well understood, including roles in glia (12, 13), and roles during development (14).

Recent studies have highlighted an important role for glia in modulating seizure susceptibility (15, 16). Glial cells are known to play many roles that impact neuronal excitability, including spatial buffering to maintain extracellular potassium concentrations and uptake of neurotransmitters at synapses (17, 18). These processes are thought to play important roles in epileptogenesis (19), yet we still know very little about the glial roles of seizure susceptibility genes. While we and others have identified *D. melanogaster* genes that function in glia to regulate seizure susceptibility (20-30), the mechanisms by which these genes impact excitability are not fully understood. Furthermore, studies that have started to uncover mechanisms by which glia regulate seizure susceptibility have generally focused on physiological roles, without testing developmental contributions. In contrast, the clinical literature increasingly recognizes that seizure susceptibility genes may play important roles during development (31). Therefore, here we sought to further explore the glial contributions of an ion transporter to seizure susceptibility, examining both developmental and physiological functions.

The *Drosophila* sodium/potassium/chloride cotransporter *Ncc69* is a great candidate for exploring developmental and glial contributions of ion transporters to the homeostasis of nervous system excitability, with the potential to discover mechanisms that are evolutionarily conserved. Pan-glial knockdown of *Ncc69* increases bang-induced seizure susceptibility, while neuronal knockdown has no effect (20, 32). Previous studies have shown similar functions for *D. melanogaster* NCC69 and its vertebrate ortholog NKCC1 (33-35). These transporters show similar kinetic profiles, are regulated by a conserved Serine/Threonine kinase, and human NKCC1 expression in *D. melanogaster* subperineurial glia (SPG) can rescue a larval nerve swelling phenotype observed in *Ncc69* mutants (34, 35). NKCC1 has been shown to impact seizure susceptibility in mouse loss-of-function experiments and in some reports of human mutations in *SLC12A2*, the gene that encodes NKCC1 (36-39). A role for NKCC1 in modulating seizure susceptibility in humans is further supported by evidence that bumetanide, a drug that blocks NKCC1 function, can be an effective anti-seizure medication in treating some types of epilepsy (40-42).

In mammals, NKCC1 plays a fundamental role in neurons, where it is responsible for creating the chloride concentration gradient that makes GABAergic signaling excitatory in the developing nervous system (43). NKCC1 is also expressed in glial cells, but its functions in these cells are not well understood (44). In *D. melanogaster, Ncc69* is expressed at higher levels in glial cells than in neurons (34, 45), providing a useful model system in which to understand the glial function of this conserved gene.

Here we show that the impact of *Ncc69* on bang-induced seizure susceptibility is specifically due to its function in neuropil ensheathing glia (EGN), and that EGN *Ncc69* also modulates susceptibility to heat-induced seizures. Using developmental stage-specific RNAi-mediated knockdown, we show that the impact of EGN *Ncc69* on seizure susceptibility in these two assays is due to functions during distinct life stages, development and adulthood. EGN are found at the interface of the cortex and the neuropil, where they provide compartmentalization, as has been most closely studied for glomeruli in the antennal lobes (46-48). While flies can develop and survive without EGN cells, disruption of their function has been shown to impact larval locomotor behavior (49), sleep (50), glutamate homeostasis (51), and phagocytic clearance of axons in the antennal lobes following injury (52-55). We further show that *Ncc69* knockdown in EGN cells has no impact on axonal clearance in response to adult nerve injury, but does increase brain volume, a phenotype that has been associated with seizure susceptibility in some neurodevelopmental disorders (56, 57). Together, these findings show that ion transporters, and glial cells more broadly, can have both developmental and physiological functions that impact nervous system homeostasis, and suggest that some of these effects may be mediated by changes in brain volume.

## Materials and Methods

### Fly stocks

Flies (*Drosophila melanogaster*) were raised on corn syrup/soy food (Archon Scientific) on a 12:12 light/dark cycle at 25°C, except for experiments utilizing Tub-Gal80ts, as described below. The following fly lines were used: repo-Gal4 (RRID:BDSC_7415), EGN-Gal4 (R56F03-Gal4, RRID:BDSC_39157), EGN (SPARC)-Gal4 (RRID:BDSC_77473), astrocyte-like glia-Gal4 (R86E01-Gal4, RRID:BDSC_45914), perineurial glia-Gal4 (R85G01-Gal4, RRID:BDSC_40436), subperineurial glia-Gal4 (R54C07-Gal4, RRID:BDSC_50472), tract ensheathing glia-Gal4 (R75H03-Gal4, RRID:BDSC_39908), cortex glia-Gal4 (R54H02-Gal4, RRID:BDSC_45784), UAS-Ncc69 RNAi (RRID:BDSC_28682) (58), TRiP UAS-GFP RNAi control (RRID:BDSC_35786), Tub-Gal80ts (RRID:BDSC_7108), w1118 (RRID:BDSC_5905), and OR85e-mCD8::GFP (59).

For developmental stage-specific knockdown experiments, Gal80ts-mediated knockdown was controlled by incubating flies at either 22°C or 29°C during defined developmental stages. For development knockdown, crosses were kept at 29°C and transferred to 22°C within 24 hours of eclosion. For embryo and larval knockdown, crosses were maintained at 29°C until the third-instar wandering larval stage, during which larvae were transferred to 22°C. For pupation knockdown, crosses were maintained at 22°C until the third-instar wandering larval stage, transferred to 29°C for pupation, and returned to 22°C within 24 hours of eclosion. For adult knockdown, flies were maintained at 22°C throughout development and transferred to 29°C within 24 hours of eclosion.

### Bang-induced seizure susceptibility assay

At least 24 hours before testing, three females and three males were placed in each vial. On the day of testing (1-2 or 5-7 days post eclosion), flies were carefully transferred to empty (foodless) vials without carbon dioxide, and with minimal mechanical impact, and then allowed to rest for approximately 20 minutes at room temperature.

Individual vials were placed on a vortex set to maximum speed and vortexed for 10 seconds. Vials were then immediately placed upright, and flies were recorded for 5 minutes. Seizure-like behavior was scored from recorded videos. Flies were scored as exhibiting seizure-like behavior if they showed inverted posture (back side down), body-part twitching lasting >1 second, or remained immobile at the bottom of the vial for >15 seconds. Recovery was defined as returning to an upright posture followed by coordinated walking or climbing for at least 1 second. Assay and video analysis were completed while blind to genotype. 12-17 vials were tested per group, and all vials had five to six flies at the time of testing. Individual data points representing each vial are plotted in Figures 1 and 2.

**Fig 1.**
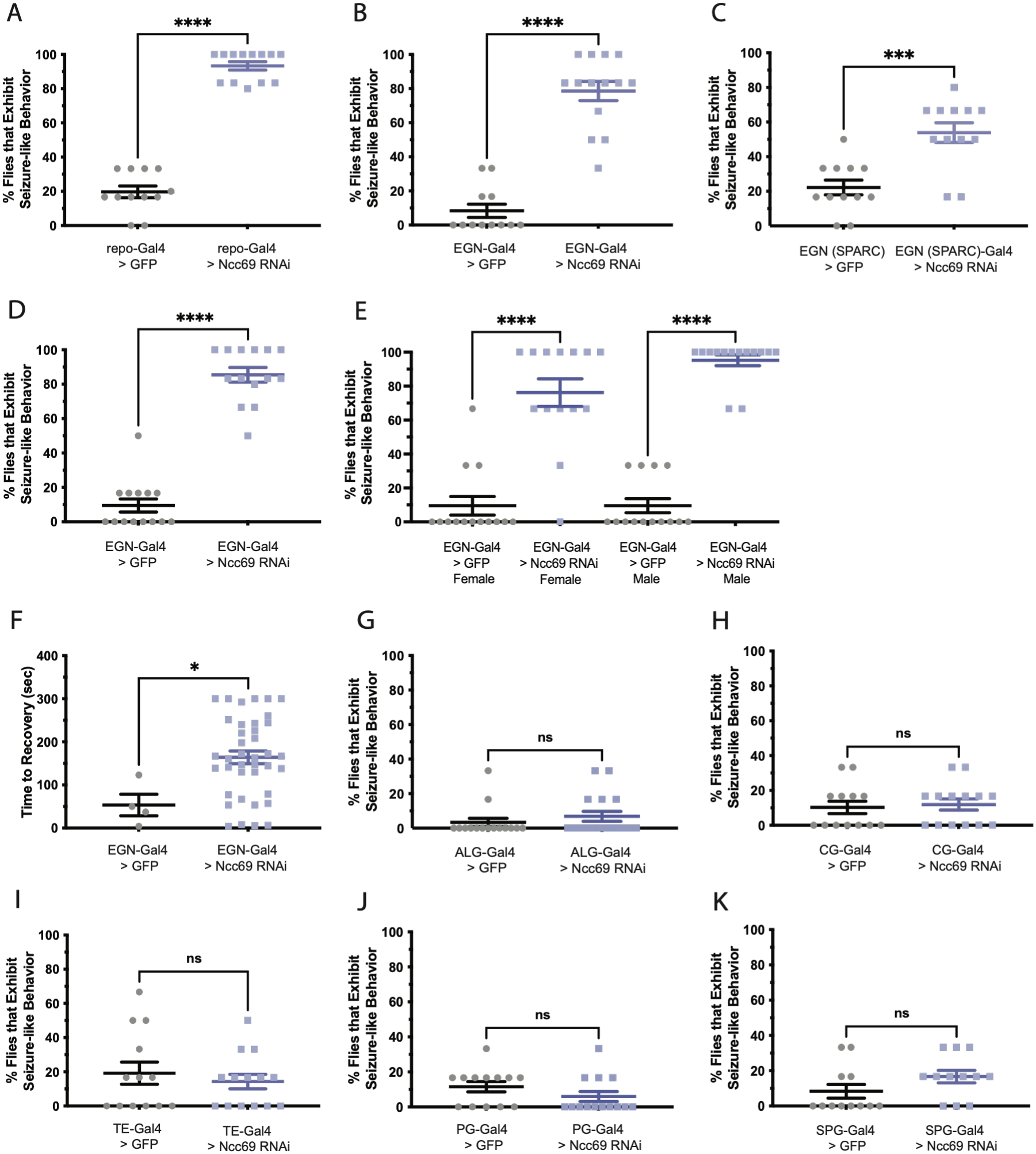
Pan-glial and EGN specific knockdown of *Ncc69* increases susceptibility to bang-induced seizure-like behavior. A) Pan-glial knockdown of *Ncc69* increases susceptibility to bang-induced seizure-like behavior in 1-2 day old flies. B-C) EGN-specific knockdown of *Ncc69* increases susceptibility to bang-induced seizure-like behavior in 1-2 day old flies. D-F) EGN specific knockdown of *Ncc69* also increases susceptibility to bang-induced seizure-like behavior in 5-7 day old flies (D), which was observed in both males and females (E) and increased time to recovery (F). Panels D-F represent data from the same experiment. G-K) *Ncc69* knockdown in other glial subtypes has no effect on susceptibility to bang-induced seizure-like behavior. (ALG, astrocyte-like glia; CG, cortex glia; TE, tract ensheathing glia; PG, perineurial glia; SPG, subperineurial glia.) Data analyzed using Student’s *t*-test or two-way ANOVA followed by Tukey’s *post hoc* test (E). Data are presented as mean ± SEM, along with all data points, each representing one vial of five to six flies, except for panel F where each data point represents a single fly. ns = not significant, * p < 0.05, *** p < 0.001, **** p < 0.0001.

**Fig 2.**
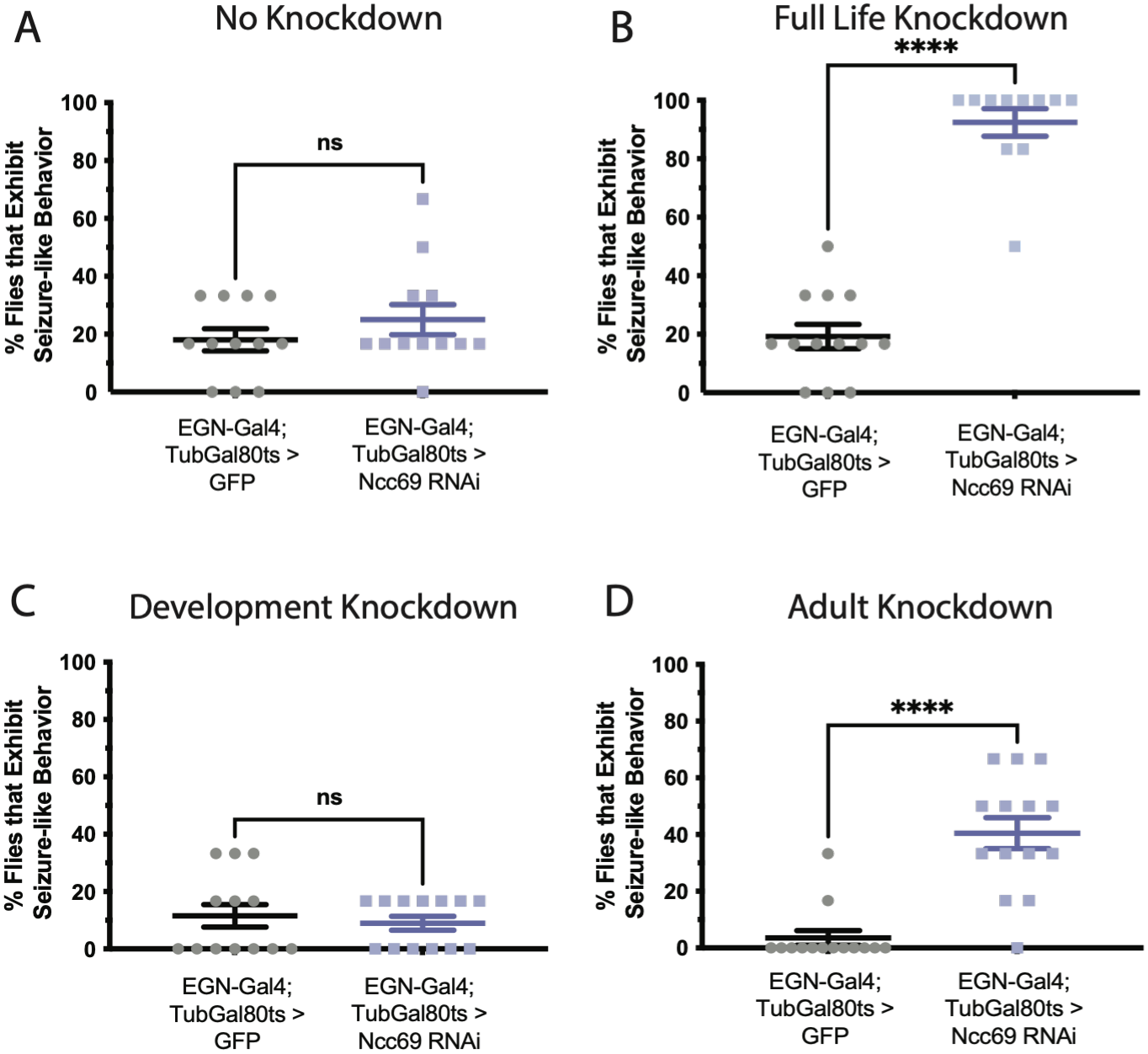
EGN knockdown of *Ncc69* during adulthood, but not development, impacts susceptibility to bang-induced seizure-like behavior. A) No Knockdown: at 22°C, Tub-Gal80ts is active, knockdown of *Ncc69* is repressed, and there is no effect of genotype. B) Full Life Knockdown: at 29°C, Tub-Gal80ts is inactive, *Ncc69* is knocked down in EGN cells, which increases susceptibility to bang-induced seizure-like behavior. C) Development Knockdown: EGN *Ncc69* knockdown during development has no impact on this behavior. After eclosion, animals were moved from 29°C to 22°C. D) Adult Knockdown: EGN *Ncc69* knockdown during adulthood increases susceptibility to bang-induced seizure-like behavior. Animals were moved from 22°C to 29°C after eclosion. Data analyzed using Student’s *t*-test. Data are presented as mean ± SEM, along with all data points, each representing one vial of six flies. ns = not significant, **** p < 0.0001.

### Heat-induced seizure susceptibility assay

At least 24 hours before testing, five females and five males were placed in each vial. All flies were tested 4-7 days post eclosion. On the day of testing, flies were carefully transferred to empty (foodless) vials without carbon dioxide, and with minimal mechanical impact, and then allowed to rest for approximately 20 minutes at room temperature.

The heat-induced seizure susceptibility assay was performed as previously (21). Briefly, individual vials were placed in a water bath heated to 41°C. Fly behavior was assessed every 15 seconds, and the number of flies exhibiting seizure-like behavior, as defined above, was recorded, while blind to genotype. 67-159 flies were tested per group.

### Axonal clearance

For this experiment, Or85e-mCD8::GFP; EGN-Gal4 control flies were generated by crossing a line in which these transgenes were recombined to w1118 controls. Or85e-mCD8::GFP; EGN-Gal4;UAS-Ncc69 RNAi flies were generated by crossing the same recombined line to the UAS-Ncc69 RNAi stock. The TRiP UAS-GFP RNAi control line used in other experiments was not used here because it generates GFP expression that would have interfered with analysis. The injured groups underwent maxillary palp ablation under CO2 anesthesia four days after eclosion. Brains from both groups were dissected nine days after ablation. Adult brains were dissected in cold 0.5% PBST, fixed in 4% paraformaldehyde (PFA) for 2-2.5 hours, washed in 0.1% PBST and then blocked in 500 μL SuperBlock™ (PBS) Blocking Buffer (Thermo Scientific, 37580) for approximately 1 hour at room temperature. Brains were then incubated overnight at 4°C with rabbit anti-GFP (Thermo Fisher Scientific, A-11122, RRID:AB_221569; 1:1000) in SuperBlock. Following washes in 0.1% PBST, brains were incubated overnight at 4°C with Alexa Fluor 488 goat anti-rabbit IgG (Invitrogen, A-11034, RRID:AB_2576217; 1:500) in 0.1% PBST. Samples were subsequently washed with 0.1% PBST and mounted on Superfrost Plus slides, within a SecureSeal spacer (Electron Microscopy Sciences, 70327-9S; 0.12mm thickness), anterior side facing the coverslip, using Fluoro-Gel II with DAPI (Electron Microscopy Sciences, 17985-51).

Z-stack images were acquired using a Nikon A1R laser scanning confocal microscope with a 40x oil-immersion objective and 1 μm z-step. DAPI was used to identify the boundaries of the antennal lobes during z-stack image acquisition. GFP fluorescence was analyzed using Fiji (https://fiji.sc, RRID:SCR_002285) (60). Z-stack maximum-intensity projections were used and the mean GFP intensity was measured across the entire antennal lobe. Background fluorescence was measured from three independent small ROIs within the antennal lobe, in regions without visible GFP signal. For each brain, the three background measurements were averaged to calculate the mean background, and antennal lobe GFP fluorescence was divided by background intensity. No noticeable differences were observed between female and male brains, which were combined for this analysis. Notably, recent analysis of female and male connectomes suggests no sexual dimorphism in the number of olfactory receptor neurons projecting to the VC1 glomerulus, which receives input from Or85e neurons (61). Six to nine brains per group were imaged and analyzed.

### Brain volume

Six- to seven-day-old adult flies were used for brain volume analysis. Females and males were analyzed separately because studies have reported that some brain region volumes are different between the sexes (62). Protocol was adapted from (63). Adult brains were dissected and immunostained as described above, with primary antibody mouse anti-Coracle (DSHB, housed at the University of Iowa, by R. Fehon in 2007, C615.16, RRID:AB_1161644; 1:10) and secondary antibody Rhodamine Red-X (RRX) donkey anti-mouse IgG (Jackson ImmunoResearch, 715-295-150, RRID:AB_2340831; 1:200). Alexa Fluor 488-conjugated phalloidin (Thermo Fisher Scientific, A12379; 1:1000) was used to stain F-actin, and was included with the secondary antibody incubation. Brains were then transferred onto poly-L-lysine-coated coverslips, dehydrated sequentially in 30%, 50%, 70%, 95%, and two times 100% ethanol for 5 minutes each, followed by clearing in two times xylenes for 10 minutes each, and then mounted in DPX (Electron Microscopy Sciences) (64). To prevent compression, brains were placed between two SecureSeal spacers stacked on top of one another.

Z-stack images were acquired with a 20X air objective and 1 μm z-step size on a Nikon A1R laser scanning confocal microscope. Brains showing evident damage to the central brain were excluded. Coracle staining labels septate junctions formed by subperineurial glia that surround the brain (65). This staining was used to determine the anterior and posterior edges of the brain during imaging. To analyze brain volume, images from the phalloidin channel were imported into FIJI and converted to 8-bit. Image scale was calibrated using a 100 μm scale bar, and voxel depth was set to 1 μm. The central brain was outlined on the section where it appeared largest, and the area outside of the central brain was removed from all sections of the stack. Brightness and contrast were standardized. Images were thresholded using the Otsu method, converted to binary, dilated for one iteration, followed by filling holes and erosion operations. The threshold was reapplied, and cross-sectional area was measured for each section using the “Limit to Threshold” setting. Brain volumes were calculated using an ImageJ macro (https://visikol.com/blog/2018/11/29/blog-post-loading-and-measurement-of-volumes-in-3d-confocal-image-stacks-with-imagej, accessed May 2025) (66). The macro measured the thresholded cross-sectional area of each section, summed the areas across the stack, and multiplied the total area by the voxel depth (1 μm) to obtain brain volume in μm3. For each sex, measurements were normalized to the average of the control brain volumes. Six to nine brains per group were imaged and analyzed.

### Statistical analysis

Bang-induced seizure susceptibility assays testing the effect of one variable were analyzed using Student’s *t*-test. Assays testing the impact of two variables were analyzed using two-way ANOVA followed by Tukey’s *post hoc* test. Heat-induced seizure susceptibility assays were analyzed using log-rank (Mantel-Cox) test. Antennal lobe GFP intensity and brain volume comparisons were analyzed using Student’s *t*-test. For all experiments, statistical comparisons were analyzed using GraphPad Prism 10 and significance was set at *p* < 0.05.

## Results

### *Ncc69* functions in neuropil ensheathing glial cells to impact susceptibility to seizure-like behavior

Glial cells play important roles in regulating ion concentrations, through the functions of ion channels and transporters. The ion transporter *Ncc69* has previously been shown to increase bang-induced seizure susceptibility when knocked down using a pan-glial driver (20, 32), a finding replicated here (Fig 1A, t(23)=17.64, *p*<0.0001). Furthermore, we found that RNAi-mediated knockdown of *Ncc69* using two different driver lines that target a specific glial subtype, neuropil ensheathing glia (EGN) (47, 67), increases bang-induced seizure susceptibility (Fig 1B, t(24)=9.943, *p*<0.0001; and Fig 1C, t(22)=4.437, *p*<0.001). This effect is seen in both 1-2 day old (Fig 1B-C) and 5-7 day old flies (Fig 1D, t(26)=13.34, *p*<0.0001), in both males and females (Fig 1E, effect of genotype F(1,52)=187.5, *p*<0.0001; female adjusted *p*<0.0001; male adjusted *p*<0.0001), and when measuring either percentage of flies exhibiting seizure-like behavior or time to recovery (Fig 1F, t(41)=2.362, *p*<0.05). The phenotype is specific to knockdown of *Ncc69* in EGN cells, as knocking down *Ncc69* in other glial subtypes has no effect on bang-induced seizure susceptibility (Fig 1G-K). Together, these data establish that the impact of *Ncc69* on seizure susceptibility is due specifically to its function in EGN cells.

### *Ncc69* functions in EGN cells during adulthood to modulate bang-induced seizure susceptibility

Next, to determine the life stage during which *Ncc69* function in EGN cells affects adult seizure susceptibility, we utilized a temperature-sensitive Gal80 allele (Tub-Gal80ts). At lower temperatures (22°C), Tub-Gal80ts acts as a transcriptional repressor, preventing Gal4-driven expression of *Ncc69* RNAi, allowing for normal *Ncc69* expression levels in EGN cells. Indeed, in animals kept at 22°C for their entire lives, there was no impact of genotype on bang-induced seizure susceptibility (Fig 2A, No Knockdown). At higher temperatures (29°C), Tub-Gal80ts is inactive, allowing for Gal4 driven expression of *Ncc69* RNAi, knocking down *Ncc69* expression levels in EGN cells. As expected, in animals kept at 29°C for their entire lives, we observed increased seizure susceptibility in the *Ncc69* RNAi group (Fig 2B, Full Life Knockdown, t(22)=11.72, *p*<0.0001), an effect similar to that seen in the absence of Tub-Gal80ts (Fig 1B and D).

To determine whether *Ncc69* function in EGN cells during development or adulthood affects adult seizure susceptibility, we conducted experiments in which animals were moved between temperatures within the first 24 hours after eclosion, and then tested for seizure susceptibility at five to seven days post-eclosion. We found that animals in which *Ncc69* was knocked down in EGN cells throughout all of development displayed no difference in bang-induced seizure susceptibility compared to controls (Fig 2C, Development Knockdown), while animals in which *Ncc69* was knocked down specifically during adulthood were susceptible to bang-induced seizures (Fig 2D, Adult Knockdown, t(26)=6.125, *p*<0.0001). These data indicate that in EGN cells, *Ncc69* plays a physiological role in adulthood to impact bang-induced seizure susceptibility, and that any role of *Ncc69* in EGN cells during development has no significant impact on this phenotype.

### EGN *Ncc69* plays a developmental role that modulates susceptibility to heat-induced seizures

We have previously linked EGN cell function to heat-induced seizure susceptibility (21). Therefore, we wished to determine whether manipulation of EGN *Ncc69* also affects this phenotype. Indeed, we found susceptibility to heat-induced seizure-like behavior was increased by knockdown of *Ncc69* in all glia (Fig 3A *χ*^2^(1)=43.77, *p*<0.0001) or specifically in EGN cells (Fig 3B *χ*^2^(1)=12.86, *p*<0.001; Fig 3C *χ*^2^(1)=5.394, *p*<0.05). Next we sought to determine whether the impact of EGN *Ncc69* on heat-induced seizure susceptibility is due to its function during development or adulthood. Using the same temperature protocols as described for the bang-induced seizure susceptibility experiments, control experiments validated use of the temperature-sensitive Tub-Gal80ts allele (Fig 3D, No Knockdown; Fig 3E, Full Life Knockdown *χ*^2^(1)=13.65, *p*<0.001). Surprisingly, we found that in this assay, it is during development that *Ncc69* knockdown in EGN cells affects adult heat-induced seizure susceptibility (Fig 3F *χ*^2^(1)=42.79, *p*<0.0001), not adulthood (Fig 3G). Furthermore, we found that it is specifically during pupation, not during embryogenesis or larval stages, that EGN expression of *Ncc69* impacts heat-induced seizure susceptibility (Fig 3H-I, *χ*^2^(1)=13.65, *p*<0.001). Together, these data show that *Ncc69* specifically, and EGN cells more broadly, play developmental functions that impact seizure susceptibility. Moreover, their impacts on bang- and heat-induced seizure susceptibility are due to functions during distinct life stages.

**Fig 3.**
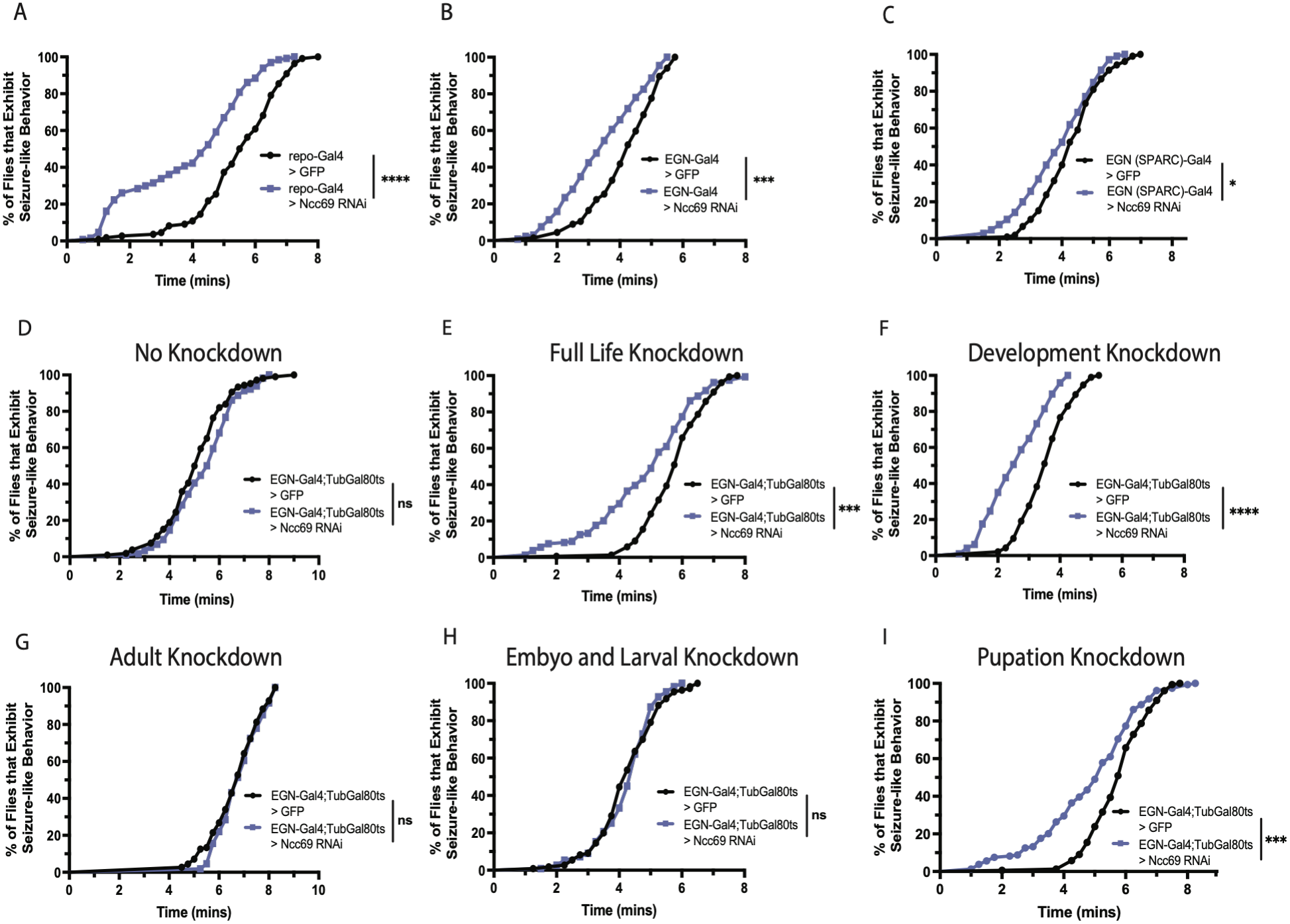
EGN knockdown of *Ncc69* during pupation impacts susceptibility to heat-induced seizures. A-C) Knockdown of *Ncc69* in all glia (A) or specifically in EGN cells (B-C) increases susceptibility to heat-induced seizures. D-E) Validation of the Tub-Gal80ts allele. At 22°C, Tub-Gal80ts is active, knockdown of *Ncc69* is repressed, and there is no effect of genotype (D). At 29°C, Tub-Gal80ts is inactive, *Ncc69* is knocked down in EGN cells, and increases susceptibility to heat-induced seizures (E). F-I) EGN *Ncc69* knockdown throughout all of development (embryogenesis through eclosion) increases susceptibility to heat-induced seizures (F), while knockdown in adulthood has no effect (G). EGN *Ncc69* knockdown during embryonic and larval stages has no impact (H), while knockdown specifically during pupation increases susceptibility to heat-induced seizures (I). Data analyzed using log-rank (Mantel-Cox) test. ns = not significant, * p < 0.05, ** p < 0.01, *** p < 0.001, **** p < 0.0001.

### *Ncc69* does not regulate the axonal clearance function of EGN cells

While EGN cells have many functions, one of the most well studied is clearing axonal debris from damaged neurons (52-54, 68). We therefore wished to determine whether disruption of *Ncc69* expression in EGN cells impacts this process. We utilized a previously published protocol for assessing axonal clearance following olfactory receptor neuron (ORN) injury (52, 53). In this assay, GFP is expressed in bilateral Or85e ORNs in the maxillary palp, which send easily visualized projections to the antennal lobes (Fig 4A). In injured animals that undergo maxillary palp ablation, these GFP-filled projections are no longer visible several days later, as they have been cleared through a process mediated by EGN cells (Fig 4B-C, t(11)=17.30, *p*<0.0001). Here, we find that *Ncc69* knockdown in EGN cells does not prevent axonal clearance in this assay. In flies with EGN knockdown of *Ncc69*, GFP is visible in the antennal lobes of uninjured control animals, and absent in the antennal lobes of injured animals (Fig 4D-F, t(13)=13.24, *p*<0.0001). This indicates that EGN-mediated axonal clearance is intact, despite *Ncc69* knockdown, suggesting that the mechanism by which *Ncc69* expression in EGN cells affects susceptibility to seizure-like behavior is independent of the clearance function of EGN cells.

**Fig 4.**
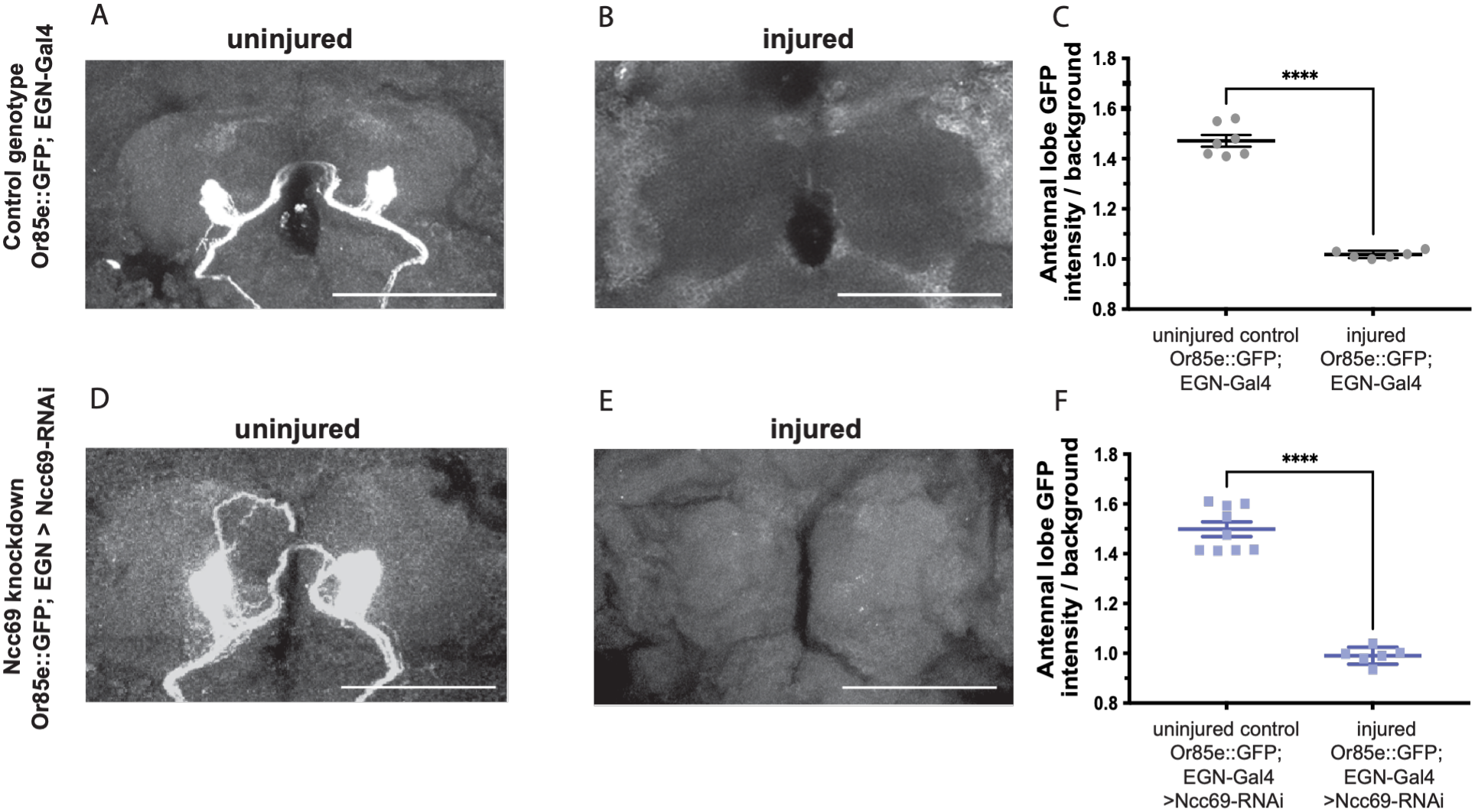
EGN *Ncc69* knockdown does not prevent axonal clearance following nerve injury. A) In uninjured control animals, Or85eGFP axons can be visualized in the antennal lobes. B) Following injury (maxillary palp ablation), GFP is no longer visible. C) Quantification of antennal lobe GFP intensity normalized to background indicates a statistically significant effect of injury for the control genotype Or85eGFP; EGN-Gal4. D-F) Antennal lobe visualization and quantification of GFP intensity for Or85eGFP;EGN>Ncc69 RNAi animals. GFP levels are significantly reduced by injury. Scale bars in A-B and D-E represent 50 μm. Data analyzed using Student’s *t*-test. Data are presented as mean ± SEM, along with all data points. **** p < 0.0001.

### EGN *Ncc69* regulates brain volume

Previous work has shown that glial knockdown of *kcc*, another cation-chloride cotransporter in the same family as *Ncc69*, increases seizure susceptibility and also increases brain volume (20). In humans, increased brain volume is sometimes associated with certain types of seizure disorders (56, 57, 69), and a small study of individuals with macrocephaly autism-epilepsy phenotypes (MAEP) suggests a link between a rare mutation in the gene that encodes NKCC1, increased brain volume, autism, and epileptic-like abnormal EEG signals (37). Therefore, we hypothesized that an increase in brain volume could be a mechanism by which *Ncc69* expression in EGN cells affects seizure susceptibility. Here we find that knockdown of *Ncc69* in EGN cells does indeed increase central brain volume in both females and males (Fig 5, females t(10)=2.062, *p*<0.05; males t(14)=5.249, *p*<0.0001), consistent with a model whereby EGN *Ncc69* may impact seizure susceptibility through its effect on brain volume.

**Fig 5.**
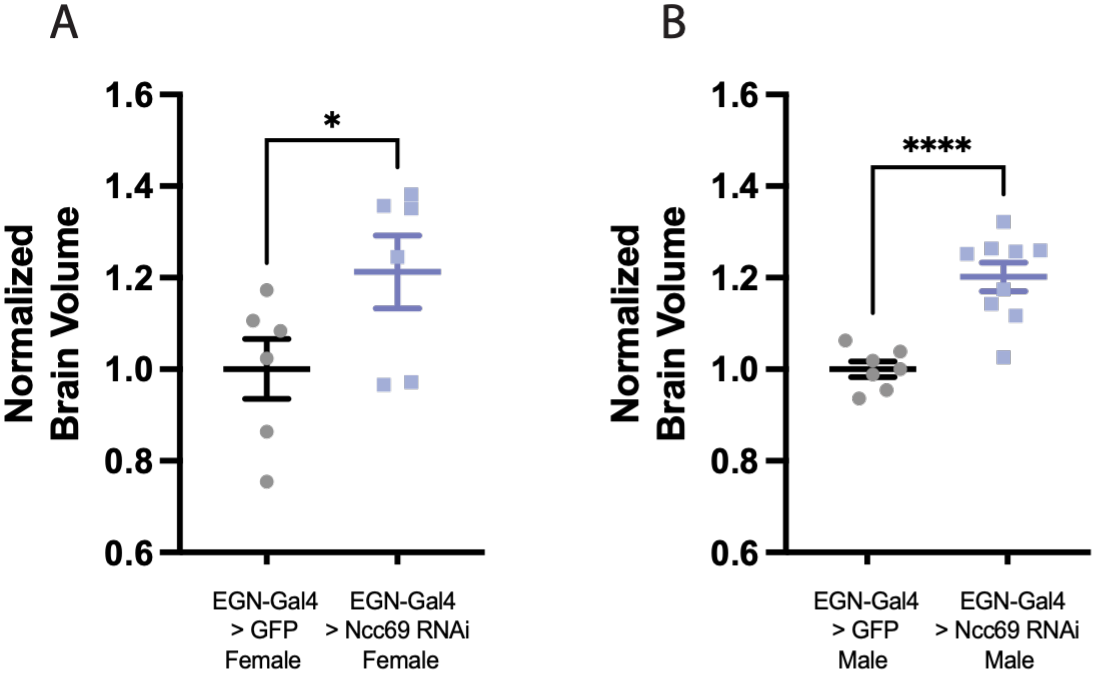
EGN *Ncc69* knockdown increases brain volume. Knocking down *Ncc69* expression in EGN cells increases brain volume in both females (A) and males (B). Data analyzed using Student’s *t*-test. Data are presented as mean ± SEM, along with all data points. * p < 0.05, **** p < 0.0001.

## Discussion

While ion channels and transporters are known to play important roles in regulating nervous system excitability, their contributions through functions in glia and during development are less well understood. Here we show that the cation-chloride cotransporter *Ncc69* impacts seizure susceptibility due to functions specifically in EGN cells, during both development and adulthood. These data add to the evidence that EGN play an important role in modulating seizure susceptibility and highlight the contributions of EGN cells across life stages. Furthermore, we provide evidence consistent with a model by which *Ncc69* knockdown in EGN may impact seizure susceptibility by increasing brain volume.

We show that the contributions of EGN *Ncc69* to two different seizure susceptibility assays are due to functions during distinct life stages (Figs 2 and 3). Previous work has established that different mechanisms can underlie susceptibility to bang- and heat-induced seizures. Genetic mutants have been identified that affect susceptibility in only one of these assays (9). Furthermore, in some genetic mutants that exhibit phenotypes in both assays, analysis of mosaic animals indicates that the effects in these assays are anatomically separable – mosaic animals were identified in which gene knockout impacted only one or the other seizure susceptibility assay (70). Anatomical separation has been further supported by a recently published study showing that cortex glia in the ventral nerve cord modulate heat-induced seizure susceptibility while cortex glia in the central brain and optic lobes modulate light-induced seizure susceptibility (26). Here, we add life stage as another dimension to the distinct mechanisms by which genes impact different seizure susceptibility assays. Additional experiments will be needed to determine whether the developmental impact on heat-induced susceptibility and the adult impact on bang-induced susceptibility as observed here are specific to *Ncc69* and EGN cell function, or applicable more broadly.

EGN have previously been linked to seizure susceptibility. We have shown that EGN knockdown of the voltage-gated potassium channel *seizure* leads to susceptibility to heat-induced seizures (21), and another group has shown that EGN knockdown of the planar cell polarity gene *prickle* leads to susceptibility to bang-induced seizures (71). Here we provide additional support for the role of EGN cells in modulating susceptibility in both of these seizure assays. These data establish EGN cells as key regulators of seizure susceptibility, alongside additional glial subtypes, including cortex glia (23, 25, 26, 72) and perineurial glia (27, 28).

The most well-studied function for EGN cells is their role in axonal clearance following adult nerve injury (52-54). There is also evidence that EGN cells, along with astrocyte-like glia, play a phagocytic role in clearing apoptotic cells during pupation (55). Notably, we observed no impact of *Ncc69* knockdown in EGN cells on axonal clearance following maxillary palp ablation (Fig 4), suggesting that the established role of EGN cells in this process is unlikely to be the mechanism underlying the impact of EGN cells on seizure susceptibility. Yet, we note that glial subtypes can compensate for each other when the function of one subtype is impaired, as has been shown for impairment of cortex glia in clearing apoptotic neurons (54, 73). Thus, additional studies would be needed to fully rule out any impact on seizure susceptibility through an impaired clearance function of EGN cells.

Here we find that EGN knockdown of *Ncc69* affects brain volume (Fig 5). Previous studies have shown that *Ncc69* expressed in a different glial subtype, subperineurial glia (SPG), regulates larval peripheral nerve volume. In this model, *Ncc69* transports solute ions from the extracellular space into SPG, where they can then move into the hemolymph (34). Without *Ncc69* transport, these ions remain in the extracellular space, drawing water with them by osmosis and increasing the volume of nerve bundles. Our data suggest that *Ncc69* may play a similar role in EGN cells, leading to the observed increase in volume of the central brain.

The literature suggests that there is a relationship between brain volume and some types of seizure disorders. In humans, increased brain volume is not a general hallmark of epilepsy (74); however, studies have linked increased brain volume in encephalitis and in developmental disorders with increased risk for seizures (56, 57, 69). Intriguingly, a small study of individuals with macrocephaly autism-epilepsy phenotypes (MAEP) identified several rare deleterious mutations in genes that regulate excitability and synaptic function, including a variant of NKCC1 (37). Our data further strengthen the connections between this conserved gene and observed phenotypes, showing that in *D. melanogaster*, glial knockdown of *Ncc69* increases brain volume and seizure susceptibility.

The data presented here provide compelling evidence that NKCC transporters play important functions in glia to regulate susceptibility to seizure-like behavior, through roles during both development and adulthood. The data are consistent with a model in which the impact of this transporter on brain volume may underlie these phenotypes. Together, these data help us better understand how the nervous system regulates its excitability in response to environmental factors, and the key roles played by glial cells during development and adulthood.

## Acknowledgements

We thank Dr. Wesley Grueber and members of the Grueber Lab for sharing reagents and advice. We also thank undergraduate students in Biology 269 Neurobiology Lab Course at Holy Cross, who piloted seizure susceptibility experiments with *Ncc69* RNAi lines. This work was supported by National Science Foundation BRC Award #2550004 (to ASH). We are thankful for Transgenic RNAi lines (Office of the Director R24 OD030002: “TRiP resources for modeling human disease”) *Drosophila* stocks obtained from the Bloomington Drosophila Stock Center (NIH P40OD018537), and for access to Barnard College’s Confocal Microscope (supported by NSF Division of Biological Infrastructure MRI #1828264).

## Notes

### Competing Interest Statement

The authors have declared no competing interest.

